# Loss of HNF1B perturbs pancreatic hormone expression and cell types in a zebrafish model

**DOI:** 10.64898/2026.12.06.771724

**Authors:** Eunice Kabanyana Mchaina, Elsa Denker, Rosemary Hoff, Oda Fløtre Kvile, Camilla H Nundal, Frode Ims, Lise Bjørkhaug, Ståle Ellingsen

## Abstract

HNF1B-MODY (MODY5) is a monogenic diabetes caused by autosomal dominant HNF1B mutations, characterised by β-cell dysfunction, pancreatic agenesis, and renal abnormalities. To investigate this disease, we generated zebrafish with early-termination mutations in the *HNF1B* homologs *hnf1ba* and *hnf1bb* to study pancreatic development. Adult heterozygous *hnf1ba^+/-^* and *hnf1bb^+/-^* zebrafish were morphologically normal. However, *hnf1ba^-/-^* larvae displayed pancreatic hypoplasia by 96 hours post-fertilisation, with loss of islet and acinar cells, hyperglycaemia, and morphological defects. *hnf1bb^-/-^* larvae developed morphological abnormalities by 120 hours post-fertilisation, with reduced endocrine cell populations and hypoglycaemia. Furthermore, whole-larva qPCR revealed decreased *hnf4a*, *pdx1*, and *ptf1a* expression and increased *nkx6.1* in both mutants. In *hnf1ba^-/-^* larvae, endocrine hormone genes (*ins*, *gcgb*, and *sst2*) were reduced, whereas *gcga* and *gcgb* expression increased in *hnf1bb^-/-^* larvae. Histological analysis of adult double heterozygotes (*hnf1ba^+/-^;hnf1bb^+/-^*) showed disorganised pancreatic architecture with vacuole-like changes and poorly defined endocrine–exocrine boundaries.

## Introduction

Diabetes mellitus, a chronic metabolic disorder characterised by persistent hyperglycaemia, and long-term macro-/microvascular disease complications, affects approximately 10.5% of the global population ^1,2^. Apart from the two major and common forms of diabetes (type 1 and 2 diabetes), Maturity Onset Diabetes Of the Young (MODY) is rare and represents 1-3% of all diabetes. MODY, dominantly inherited and occurring before the age of 30, is primarily associated with β-cell dysfunction, leading to reduced or impaired insulin production ^3^. MODY includes a spectrum of subtypes distinguished as MODY1-14, where each subtype is attributed to pathogenic heterozygous mutations in different genes, causing a diverse array of phenotypes in affected individuals ^3–5^.

HNF1B (encoded by the *HNF1B* gene) belongs to a family of transcription factors known as hepatocyte nuclear factors (HNFs), which play a role during embryonic development of several organs such as kidneys, pancreas, liver and intestines. Further, it is assumed that the HNFs form an interconnected transcriptional network, and that disruption of this network can lead to a multisystemic disease, as outlined in HNFs associated MODYs such as HNF4A-MODY, HNF1A-MODY, and HNF1B-MODY ^4^. Yet, the underlying molecular mechanisms for developing such heterogeneous clinical features remain unresolved. Typically, HNF1B-MODY (also known as MODY5) is considered the most severe, with patients exhibiting kidney abnormalities, impaired liver function, pancreatic hypoplasia and, on occasion, genital tract malformations. A hallmark of HNF1B-MODY, and different from other MODY subtypes, is renal cystic disease and unresponsiveness to conventional antidiabetic medications (e.g., sulfonylureas), resulting in the need for insulin therapy ^4,6,7^.

The network of HNFs plays a vital role during pancreas development by regulating pancreatic progenitor cells and their subsequent differentiation into mature pancreatic cell types ^4^. Pancreatic tissues emerge from common precursor cells from the dorsal and ventral foregut endoderm. A combination of extrinsic and intrinsic developmental signals guides organogenesis. Extrinsic factors modulate the response and interactions between intrinsic factors, by positively or negatively regulating the various signalling pathways. Intrinsic factors, including but not limited to HNFs, endoderm specification factors (*Sox17* and *Foxa3*), pancreatic lineage determinants (*Onecut1*, *Pdx1*, *NeuroD1*, and *Ptf1a*), and endocrine differentiation factors (*Nkx2.2*, *Nkx6.1*, *Nkx6.2*, *Islet-1*, and *Pax6b*), exhibit varied expression profiles throughout pancreatic tissue development. *Hnf1b*, on the other hand, is expressed at nearly all stages of pancreas development, including specification of the pre-pancreatic endoderm, growth and branching of the precursor epithelium, development of ductal and acinar cells, and regulation of endocrine progenitors ^8,9^.

Furthermore, investigations employing murine and zebrafish models have shown the important role of HNF1B in endoderm patterning. More specifically, murine and zebrafish models with homozygous *HNF1B* loss-of-function mutations exhibited profound endodermal patterning defects during development, leading to mortality, thereby reinforcing the essential role of HNF1B in early embryogenesis ^10–13^. A disparity in *HNF1B* gene dosage between animal models and humans, however exists, illustrated by heterozygous *HNF1B* loss-of-function mutation resulting in murine models exhibiting normal pancreas development and lacking clinical phenotypes ^12,13^. Still, these transgenic murine models have provided insights into the trajectory of HNF1B-MODY.

Due to the whole genome duplication in teleosts ^14^, the *HNF1B* gene in humans has two orthologues in zebrafish, identified as the paralogs *hnf1ba* and *hnf1bb*. While *hnf1ba* shares 82% gene similarity with *HNF1B* in humans, *hnf1bb* shows 71% gene similarity ^15^. Single-cell transcriptomics data reveal a broader expression profile for *hnf1ba* in zebrafish, compared to *hnf1bb* ^16^. While there are still knowledge gaps regarding the functional role of *hnf1bb*, *hnf1ba* exhibits the same expression patterns and shares similar functional domains as *HNF1B,* with differences predominantly within the interdomain space ^17^.

In the present study, we used gene editing in zebrafish to investigate the effects of HNF1B-MODY-associated loss-of-function mutations in *hnf1ba* and *hnf1bb* on pancreatic development and function. The consequences of *hnf1ba* or *hnf1bb* loss on larval morphology, biochemical markers, pancreatic exocrine and endocrine tissue development, and gene expression were investigated in zebrafish larvae. The study also examined adult double heterozygous mutants (*hnf1ba^+/-^; hnf1bb^+/-^*) for abnormalities in pancreatic tissue organisation and structure.

## Results

### Generation of a *hnf1ba- and hnf1bb*-modified zebrafish model

A frameshift deletion mutation was introduced into *hnf1ba* at positions c.47–57 using CRISPR–Cas9. This deletion, confirmed by DNA sequencing, causes a frameshift resulting in a premature stop codon at amino acid residue 43 within the dimerisation domain, thereby generating a functional knockout of *hnf1ba*. Targeting of *hnf1bb* using CRISPR–Cas9 generated a frameshift delins mutation at positions c.73–82. DNA sequencing confirmed the mutation, which introduces a premature stop codon at amino acid 47 within the dimerisation domain, suggesting disruption of *hnf1bb* function.

The correspondence between *HNF1B* exons and their associated functional domains in human and zebrafish is illustrated in Fig. 1A. Human *HNF1B* and zebrafish *hnf1ba* share similar coding sequence and protein lengths (1,674 bp/557 amino acids and 1,668 bp/555 amino acids, respectively), whereas zebrafish *hnf1bb* encodes a slightly shorter protein (1,599 bp/532 amino acids) ^15^. The gene consists of nine exons that encode four functional domains: a dimerisation domain, a POU-specific domain, a POU homeodomain, and a transactivation domain (Fig. 1A) ^15,17^. Further comparative analysis of DNA and amino acid sequences across multiple species, including human, chimpanzee, mouse, rat, salmon, goldfish, and zebrafish, demonstrated high conservation of the genetically modified region (Fig. 1B-C). Notably, in teleosts, the *hnf1b* gene is predicted to be translated with or without the first four N-terminal amino acids, with the second start codon showing higher conservation across species, including humans. Therefore, the protein nomenclature of the hnf1b mutations generated in zebrafish follows the amino acid numbering corresponding to the conserved human N-terminus. Based on this numbering, the *hnf1ba* and *hnf1bb* mutant alleles introduce frameshift mutations resulting in p.(Leu16Trpfs*23) and p.(Val25Leufs*18), respectively, and are hereafter referred to as hnf1ba^L16fs^ and hnf1bb^V25fs^.

**Figure 1.**
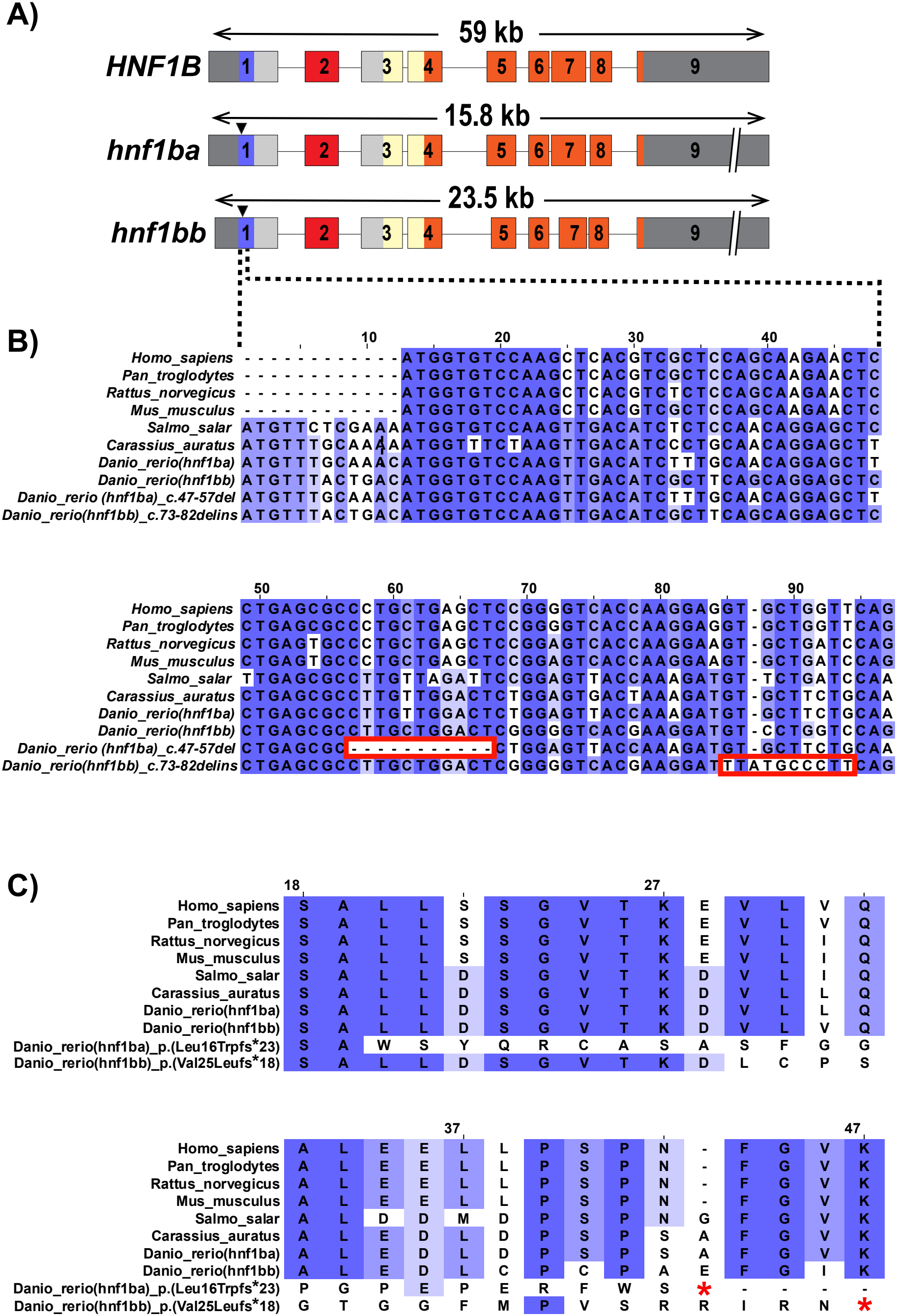
Genomic structure and sequence conservation of *hnf1b*. **(A)** The nine exons of zebrafish *hnf1ba* and *hnf1bb* correspond to the exon structure of human *HNF1B* and encode four functional domains: the dimerisation domain (blue), POU-specific domain (red), POU-homeodomain (yellow), and transactivation domain (orange) ^15,17^. Truncation of exon 9 in *hnf1ba* and *hnf1bb* is illustrated with diagonal lines. Black arrowheads indicate the positions of the exon 1 mutations in *hnf1ba* and *hnf1bb*. **(B, C)** Comparative alignments of **(B)** DNA and **(C)** protein sequences showing the positions of the CRISPR-induced knockout mutations in *hnf1ba* (c.47–57; p.(Leu16Trpfs*23)) and *hnf1bb* (c.73–82; p.(Val25Leufs*18)) within the dimerisation domain encoded by exon 1. Human *HNF1B*, zebrafish *hnf1ba*, and *hnf1bb* coding sequences are 1,674, 1,668, and 1,599 nucleotides long and encode proteins of 557, 555, and 532 amino acids, respectively. In teleosts, *hnf1b* is predicted to include an additional 12 nucleotides upstream, resulting in four extra N-terminal amino acids. However, amino acid numbering in this study follows the conserved human N-terminus. Sequence alignments include human (*Homo sapiens*), chimpanzee (*Pan troglodytes*), mouse (*Mus musculus*), rat (*Rattus norvegicus*), salmon (*Salmo salar*), goldfish (*Carassius auratus*), and zebrafish (*Danio rerio*).

Subsequently, the *hnf1b* mutants were used to establish stable heterozygous lines carrying the *hnf1ba*^L16fs^ *or hnf1bb*^V25fs^ allele (*hnf1ba^+/−^* and *hnf1bb^+/−^*, respectively) through repeated outcrossing with *hnf1ba^+/+^*;*hnf1bb^+/+^* (wild-type) zebrafish. Despite the genetic modification, no noticeable morphological phenotypes were detected (*e.g.* low weight) in the heterozygous *hnf1b* zebrafish line.

### Morphological abnormalities and metabolic changes in *hnf1b* homozygous larvae

Due to the lack of obvious morphological phenotypes in *hnf1b* heterozygous mutants, it was warranted to determine whether *hnf1b* homozygous (*hnf1ba^-/-^* and *hnf1bb^-/-^*) mutants would exhibit disease-relevant phenotypes. Homozygous *hnf1ba^-/-^* larvae exhibited normal development up to 48 hpf, after which severe phenotypes emerged. By 72 hpf, distinct mutant characteristics, including a curved tail, pericardial oedema, blood accumulation, reduced heart rate, impaired movement, an enlarged yolk sac and short body length were evident, compared to wild-type larvae. The latter characteristic may be correlated with the enlarged yolk sac, suggesting potential malabsorption issues that could contribute to reduced growth ^18^. Selected phenotypes are shown at 96 hpf in Fig. 2A (solid red outlines) and Supplementary Movie S1.

**Figure 2.**
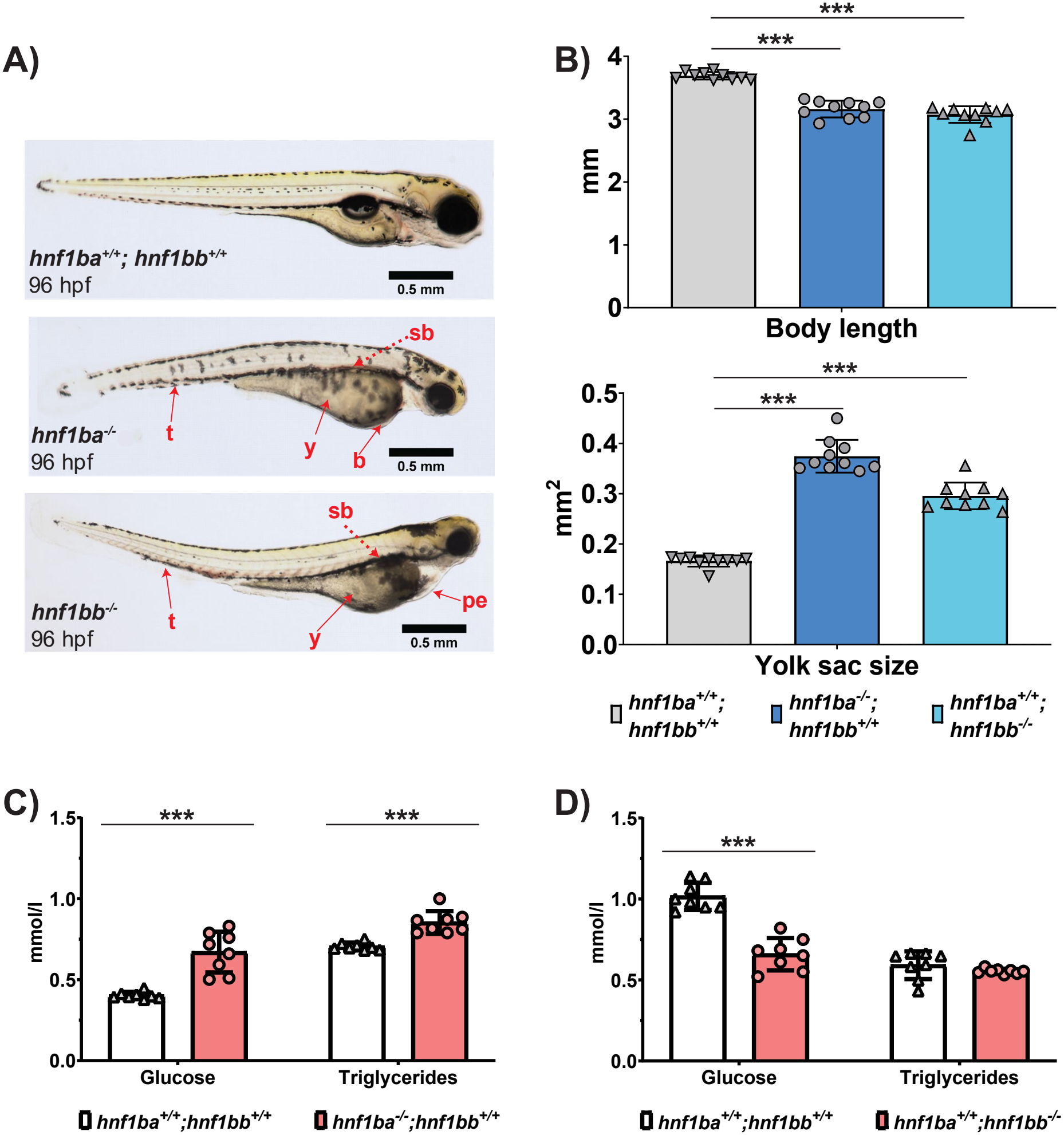
Morphological and metabolic differences among *hnf1ba^+/+^*;*hnf1bb^+/+^* (wild-type), *hnf1ba^-/-^* and *hnf1bb^-/-^* larvae. **(A)** To illustrate morphological alterations, wild-type, *hnf1ba^-/-^,* and *hnf1bb^-/-^* larvae were imaged in lateral view. Solid red lines indicate distinctive features differentiating the homozygous mutants (*hnf1ba^-/-^* and *hnf1bb^-/-^*) from wild-type larvae, while dotted lines denote missing structures. b, blood accumulation; pe, pericardial oedema; sb, swim bladder; t, tail; y, yolk sac. Scale bar = 0.5 mm. **(B)** Body length and yolk sac area were measured in 96 hpf wild-type, *hnf1ba^-/-^*, and *hnf1bb^-/-^* larvae (n = 10 per group). White bars represent wild-type; blue bars represent *hnf1ba^-/-^*; turquoise bars represent *hnf1bb^-/-^*. **(C)** Glucose and triglyceride levels were measured from pooled 96 hpf wild-type and *hnf1ba^-/-^* larvae (n = 8 biological replicates per genotype). **(D)** Glucose and triglyceride levels were measured from pooled 120 hpf wild-type and *hnf1bb^-/-^* larvae (n = 8 biological replicates per genotype). **(C-D)** White bars represent wild-type; orange bars represent mutant larvae. **(B - D)** Data are presented as mean ± SD. Statistical significance for panel B was assessed using Welch’s ANOVA followed by Dunnett’s T3 multiple comparisons test, while panels C and D were analysed using Welch’s t-test. Asterisks indicate significance levels: ***p < 0.001.

In contrast, homozygous *hnf1bb^-/-^* larvae exhibited normal development until 96 hpf, after which morphological abnormalities became apparent. By 120 hpf, phenotypes, which included a curved tail, enlarged yolk sac, pericardial oedema, and slow or absent movement, were consistently observed. Fig. 2A (solid red outlines) and Supplementary Movie S1 illustrate the phenotype appearances at 96 hpf. The mutant larvae also lacked a swim bladder (dotted red outlines), and some *hnf1ba^-/-^* individuals displayed large grey opacities surrounding the cornea (data not shown).

Quantification of body length and yolk sac size at 96 hpf showed that wild-type larvae measured 3.7 mm in length, compared with 3.2 mm and 3.1 mm for *hnf1ba^-/-^* and *hnf1bb^-/-^* larvae, respectively (Fig. 2B). The average yolk sac area was 0.17 mm² in wild-type larvae, 0.37 mm² in *hnf1ba^-/-^* larvae, and 0.30 mm² in *hnf1bb^-/-^* larvae (Fig. 2B).

Interestingly, the phenotypic range varied widely between the siblings, mirroring variable penetrance similar to reported observations in HNF1B-MODY families ^5,19^. Whereas homozygous *hnf1ba^-/-^* larvae exhibited terminal phenotypes by 5 days post-fertilisation (dpf), with only a few individuals surviving beyond this stage, homozygous *hnf1bb^-/-^* larvae developed disease phenotypes later, whereby most survived past 5 days dpf.

Due to enlarged yolk sac and growth arrest observed in the mutant larvae, it was relevant to investigate potential malabsorption disturbances. Therefore, glucose and triglyceride levels were measured. Since disease phenotypes emerged at different developmental stages in *hnf1ba^-/-^* and *hnf1bb^-/-^* larvae, analyses were performed at distinct time points.

Glucose and triglyceride levels were measured in pooled 96 hpf larvae from wild-type and *hnf1ba^-/-^* genotypes (n = 8 biological replicates per genotype). *hnf1ba^-/-^* larvae exhibited significantly elevated glucose and triglyceride levels compared to wild-type controls, consistent with impaired regulation of glucose and lipid metabolism (Fig. 2C). In contrast, glucose and triglyceride levels were measured in pooled 120 hpf larvae from wild-type and *hnf1bb^-/-^* genotypes (n = 8 biological replicates per genotype) (Fig. 2D). Interestingly, *hnf1bb^-/-^* larvae displayed significantly reduced glucose levels relative to wild-type controls while triglyceride levels were comparable between the groups, suggesting distinct roles for the two paralogs in metabolic homeostasis. Nevertheless, it is important to note that glucose levels differed between wild-type larvae at 96 and 120 hpf. A plausible explanation is that pancreatic islets continue to mature during this developmental period, accompanied by ongoing changes in endocrine function and glucose homeostasis ^20–22^.

Furthermore, we investigated whether hyperglycaemia, a characteristic feature of HNF1B-MODY patients, was present in zebrafish heterozygous mutants (*hnf1ba^+/-^* and *hnf1bb^+/-^*), despite the absence of obvious morphological phenotypes. Glucose levels were therefore measured in 6-month-old sibling zebrafish of the following genotypes: *hnf1ba^+/+^;hnf1bb^+/+^* (wild-type), *hnf1ba^+/-^*, and *hnf1bb^+/-^*. Homozygous mutants were not included in this analysis because they did not survive to adulthood.

After a 48-hour fasting period, blood glucose levels were measured using a glucose meter at baseline (pre-feeding) and at 1 and 4 hours postprandially (Supplementary Table S3). However, no statistically significant differences in blood glucose levels were detected between genotypes at any time point.

### Reduced population of endocrine and exocrine cells in *hnf1b^-/-^* mutants

The lipid-glycemic parameters observed in the homozygous *hnf1ba^-/-^* and *hnf1bb^-/-^* mutants prompted further investigation of the distribution of islet and exocrine cells. Thus, the ability of *hnf1ba^-/-^* and *hnf1bb^-/-^* mutants to develop the pancreas was examined by IHC in 96 hpf larvae, and the results are presented in Figure 3. This developmental stage was selected because of the low survival rate of *hnf1ba^-/-^* larvae beyond 5 dpf. To initially assess exocrine and endocrine pancreas formation, immunostaining for carboxypeptidase A (CpA) and Islet-1 (Isl1) was performed in *hnf1ba^+/+^*;*hnf1bb^+/+^* (wild-type), *hnf1ba^-/-^*, and *hnf1bb^-/-^* larvae. CpA was used as a marker of acinar cells constituting the exocrine pancreas, while Isl1 labels endocrine cells, including β-cells ^8,23^. The majority of *hnf1ba^-/-^* larvae (12 of 15) lacked detectable signals for both Isl1 and CpA. In the few mutants where staining was observed, cell numbers were markedly reduced compared to wild-type larvae (Fig. 3A, B). Quantification of Isl1-positive cells revealed a pronounced decrease from 25.0 ± 3.1 cells per islet in wild-type larvae to 2.1 ± 5.8 in *hnf1ba^-/-^* larvae (Fig. 3J; values represent mean ± SD). In addition, some mutants displayed a disorganised distribution of exocrine cells (Supplementary Fig. S1).

**Figure 3.**
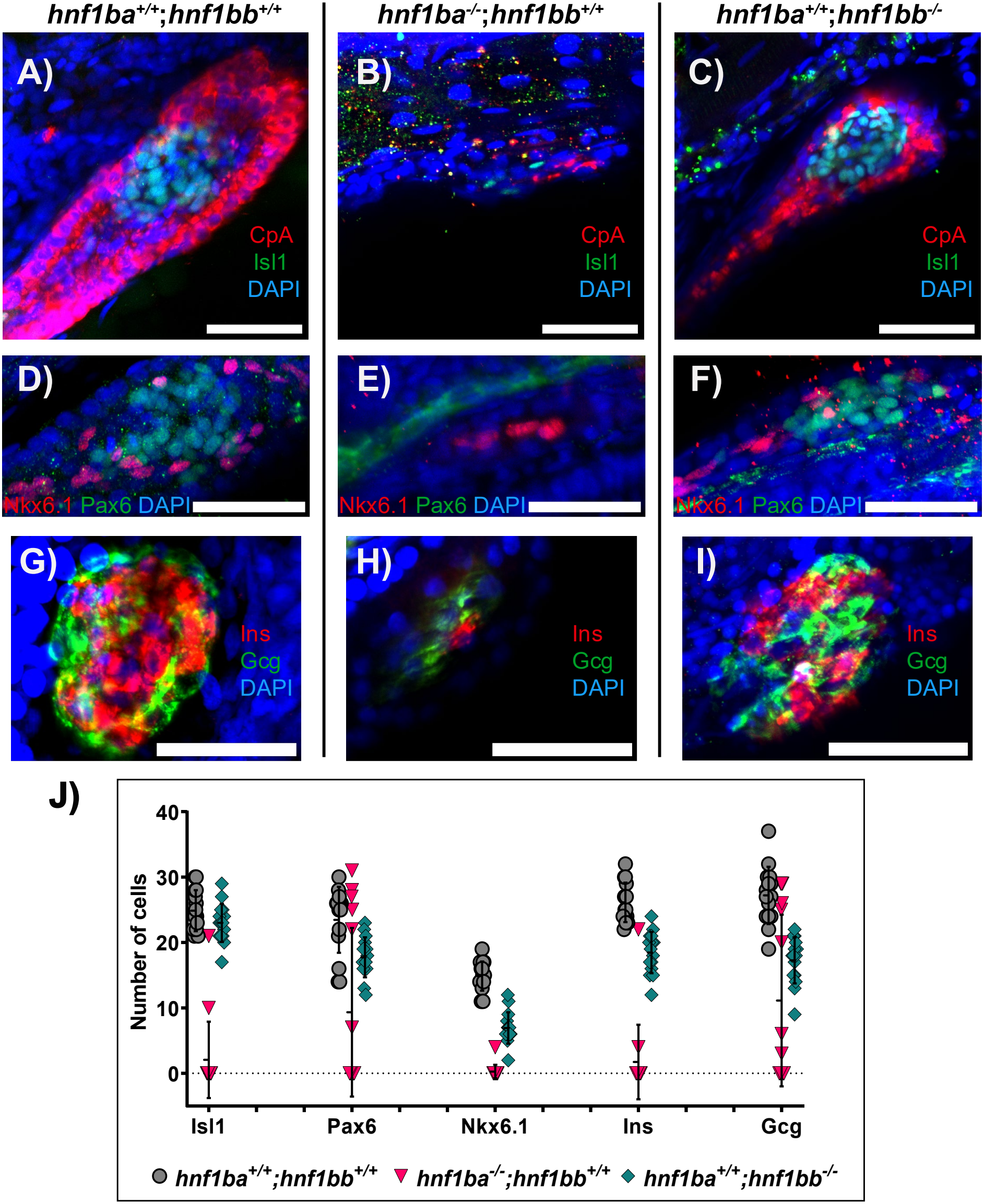
Analysis of endocrine and exocrine pancreas development in 96 hpf zebrafish larvae. Representative images of pancreatic structure in **(A, D, G)** *hnf1ba^+/+^;hnf1bb^+/+^*, **(B, E, H)** *hnf1ba^-/-^;hnf1bb^+/+^*, and **(C, F, I)** *hnf1ba^+/+^;hnf1bb^-/-^* larvae are shown. **(A-C)** The exocrine pancreas was visualised using carboxypeptidase A (CpA) immunostaining, which labels acinar cells (red), the primary component of the exocrine pancreas. The endocrine pancreas was identified by Islet-1 (Isl1) immunostaining (green), a marker of pancreatic islet cells. **(D-F)** Immunostaining for Nkx6.1 (red) and Pax6 (green) identifies endocrine progenitor and differentiated endocrine cell populations. **(G-I)** Immunostaining for Insulin-positive β-cells (red) and Glucagon-positive α-cells (green) across genotypes. DAPI was used for nuclear staining (blue); scalebar, 30 µm. **(J)** Quantification of Isl1-, Pax6-, Nkx6.1-, Insulin-, and Glucagon-positive cells. Data represent mean ± SD (n = 15 larvae per genotype).

In contrast, *hnf1bb^-/-^* larvae retained detectable CpA and Isl1 staining (Fig. 3C). The number of Isl1-positive cells was only modestly reduced compared with wild-type controls (25.0 ± 3.1 in wild-type versus 23.0 ± 2.9 in *hnf1bb^-/-^* larvae), indicating largely preserved early pancreatic development.

Following this initial assessment, further IHC analyses were performed using markers of endocrine differentiation, including Pax6, Nkx6.1, Insulin and Glucagon (Fig. 3D-I). Consistent with the Isl1 and CpA results, most *hnf1ba^-/-^* larvae lacked detectable expression of these markers. Among the few mutants showing positive staining, substantial variability in endocrine cell numbers was observed (p < 0.001). Quantitative analysis revealed a marked reduction in Pax6-positive cells (23.5 ± 5.0 in wild-type vs 9.3 ± 12.9 in *hnf1ba^-/-^* larvae), Nkx6.1-positive cells (14.9 ± 2.2 vs 0.3 ± 1.0), Insulin-positive β-cells (26.1 ± 3.0 vs 1.7 ± 5.7), and Glucagon-positive α-cells (27.2 ± 4.4 vs 11.1 ± 13.1).

By comparison, *hnf1bb^-/-^* larvae displayed a milder endocrine phenotype. Pax6-positive cell numbers were reduced but remained closer to wild-type levels (23.5 ± 5.0 in wild-type vs 17.7 ± 3.1 in *hnf1bb^-/-^* larvae) (Fig. 3F). Insulin-positive β-cells were also reduced relative to wild-type larvae (26.1 ± 3.0 vs 18.5 ± 3.2), while moderate reductions were observed in Nkx6.1-positive cells (14.9 ± 2.2 vs 6.9 ± 2.4) and Glucagon-positive α-cells (27.2 ± 4.4 vs 17.3 ± 3.5) (Fig. 3F, I).

Additionally, because distinct phenotypes were observed in *hnf1ba* and *hnf1bb* mutants, we examined the expression of both paralogues in the pancreas of wild-type larvae at 96 hpf using in situ hybridisation. As shown in Supplementary Fig. S2, *hnf1ba* expression was clearly detected. In comparison, *hnf1bb* signal was weak and more difficult to resolve. These observations are consistent with previously published transcriptomic datasets ^24,25^.

### *hnf1b^-/-^* mutants exhibit dysregulation of pancreatic genes and hormones

Given the reduction of both endocrine and exocrine cell markers in the mutants, we next investigated if the loss of *hnf1b* paralogs affects the expression of genes involved in the pancreatic organogenesis network ^23^. RNA was isolated from pooled zebrafish larvae at 96 hpf for *hnf1ba^+/+^*;*hnf1bb^+/+^* (wild-type) and *hnf1ba^-/-^* genotypes, and at 120 hpf for wild-type and *hnf1bb^-/-^* genotypes. Each RNA sample consisted of pools of 25 larvae per genotype, and gene expression was assessed by qPCR.

We analysed the expression of genes involved in pancreatic development and differentiation, including endodermal and pancreatic progenitor markers (*sox17*, *foxa3*), transcriptional regulators (*hnf1ba*, *hnf1bb*, *hnf1a*, *hnf4a*, *onecut1*), endocrine and exocrine lineage determinants (*pdx1*, *neurod1*, *ptf1a*, *nkx6.1*, *nkx6.2*, *nkx2.2a*, *isl1a*, *pax6b*), and hormone-producing genes (*ins*, *insb*, *gcga*, *gcgb*, *sst2*). As housekeeping genes, we used *tmem50a* and *uba52* (Fig. 4). Unless otherwise stated, statistical significance refers to differences that remained significant after false discovery rate (FDR) correction (Q ≤ 0.1) to account for multiple testing. Selected genes that did not show significant expression changes are presented in Supplementary Fig. S3.

**Figure 4.**
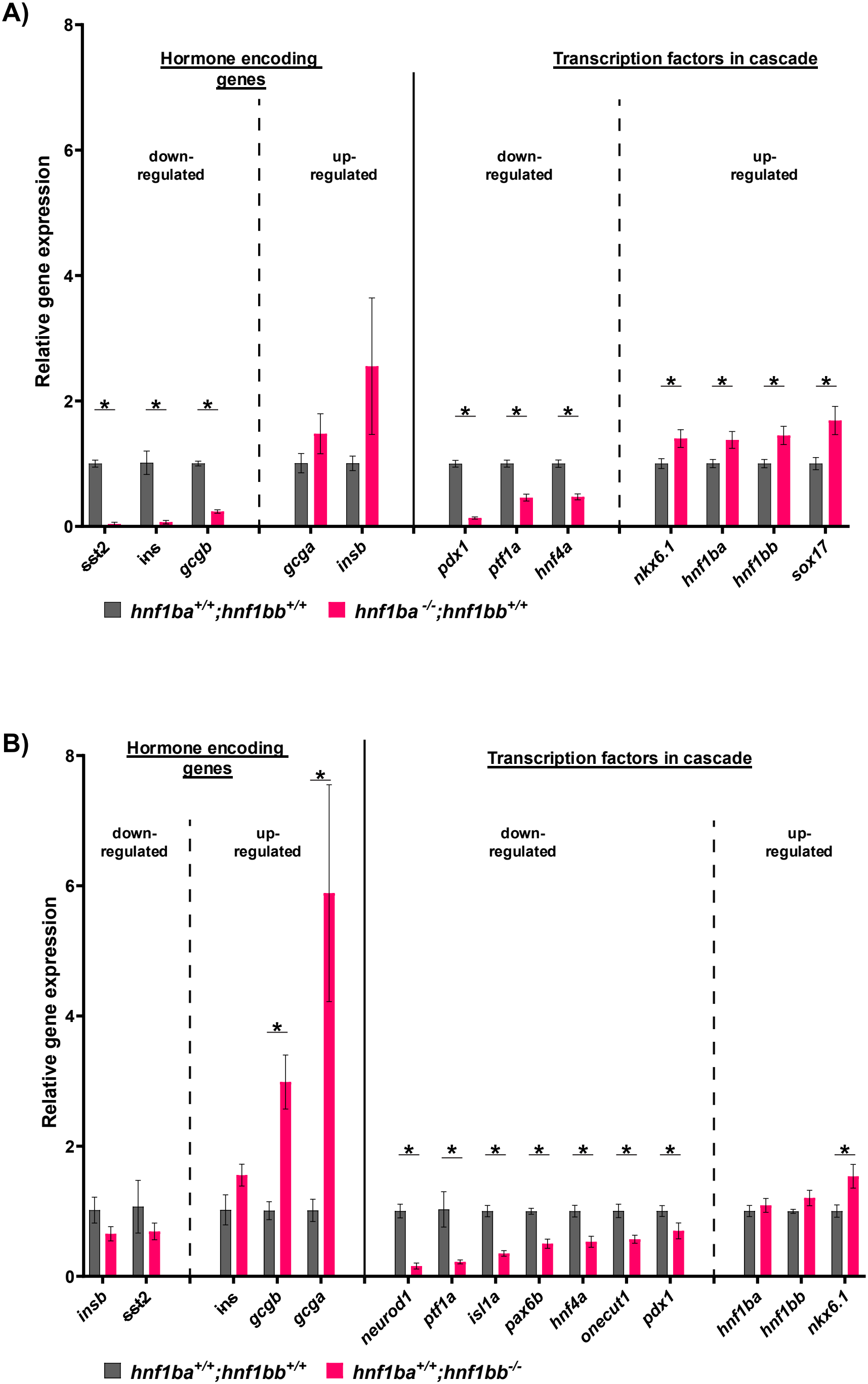
Altered expression of hormone-encoding genes and transcription factors involved in pancreatic development following loss of *hnf1b* paralogs. Relative mRNA expression levels of hormone-encoding genes and pancreatic transcription factors were assessed by qPCR in **(A)** 96 hpf *hnf1ba^+/+^*;*hnf1bb^+/+^* and *hnf1ba^-/-^;hnf1bb^+/+^* zebrafish larvae and **(B)** 120 hpf *hnf1ba^+/+^*;*hnf1bb^+/+^* and hnf1ba^+/+^;*hnf1bb^-/-^* larvae. ΔCt values were normalised to the housekeeping genes *tmem50a* and *uba52*. Data are presented as mean ± SD from six independent biological replicates per genotype. Hormone-encoding genes and transcription factors are shown separately, with downregulated and upregulated genes grouped accordingly. Statistical significance was assessed using multiple unpaired two-tailed t-tests with Welch’s correction, followed by false discovery rate (FDR) correction using the two-stage step-up method of Benjamini, Krieger, and Yekutieli (Q ≤ 0.1) ^26^. * indicates genes with significant changes in expression after FDR correction.

In *hnf1ba^-/-^* larvae, the majority of genes analysed showed increased expression relative to wild-type controls. Notably, *nkx6.1*, *sox17*, and both *hnf1b* paralogs were significantly upregulated. In contrast, expression of important pancreatic regulators (*pdx1*, *ptf1a*, *hnf4a*) and hormone genes (*sst2*, *ins*, *gcgb*) was significantly reduced (Fig. 4A).

In *hnf1bb^-/-^* larvae, gene expression changes were predominantly characterised by downregulation. Significant decreases were observed for *neurod1*, *ptf1a*, *isl1a*, *pax6b*, *hnf4a*, *onecut1*, and *pdx1*. Among the genes analysed, *nkx6.1* was the only transcript showing a significant increase. Hormone gene expression was moderately affected, with *insb* and *sst2* showing non-significant reductions, and *ins* trending upward without reaching significance. In contrast, *gcga* and *gcgb* were significantly increased (Fig. 4B).

Thus, these data indicate that loss of *hnf1ba* and *hnf1bb* results in distinct transcriptional responses within the pancreatic gene regulatory network, suggesting paralog-specific roles in pancreatic development and endocrine differentiation.

### Combined reduction of *hnf1ba* and *hnf1bb* affects pancreatic organisation

Since homozygous mutants exhibited severe phenotypes while single heterozygotes showed no obvious abnormalities, we investigated if a combined reduction in *hnf1ba* and *hnf1bb* gene dosage would produce phenotypes more closely resembling HNF1B-MODY. To test this, we generated double heterozygous zebrafish (*hnf1ba^+/-^*;*hnf1bb^+/-^*) and compared them with wild-type fish (*hnf1ba^+/+^;hnf1bb^+/+^*). In 6-month-old zebrafish, pancreas morphology was assessed by H&E staining, and IHC for Insulin and Glucagon (Fig. 5A–D), and blood glucose levels were measured (Fig. 5E).

**Figure 5.**
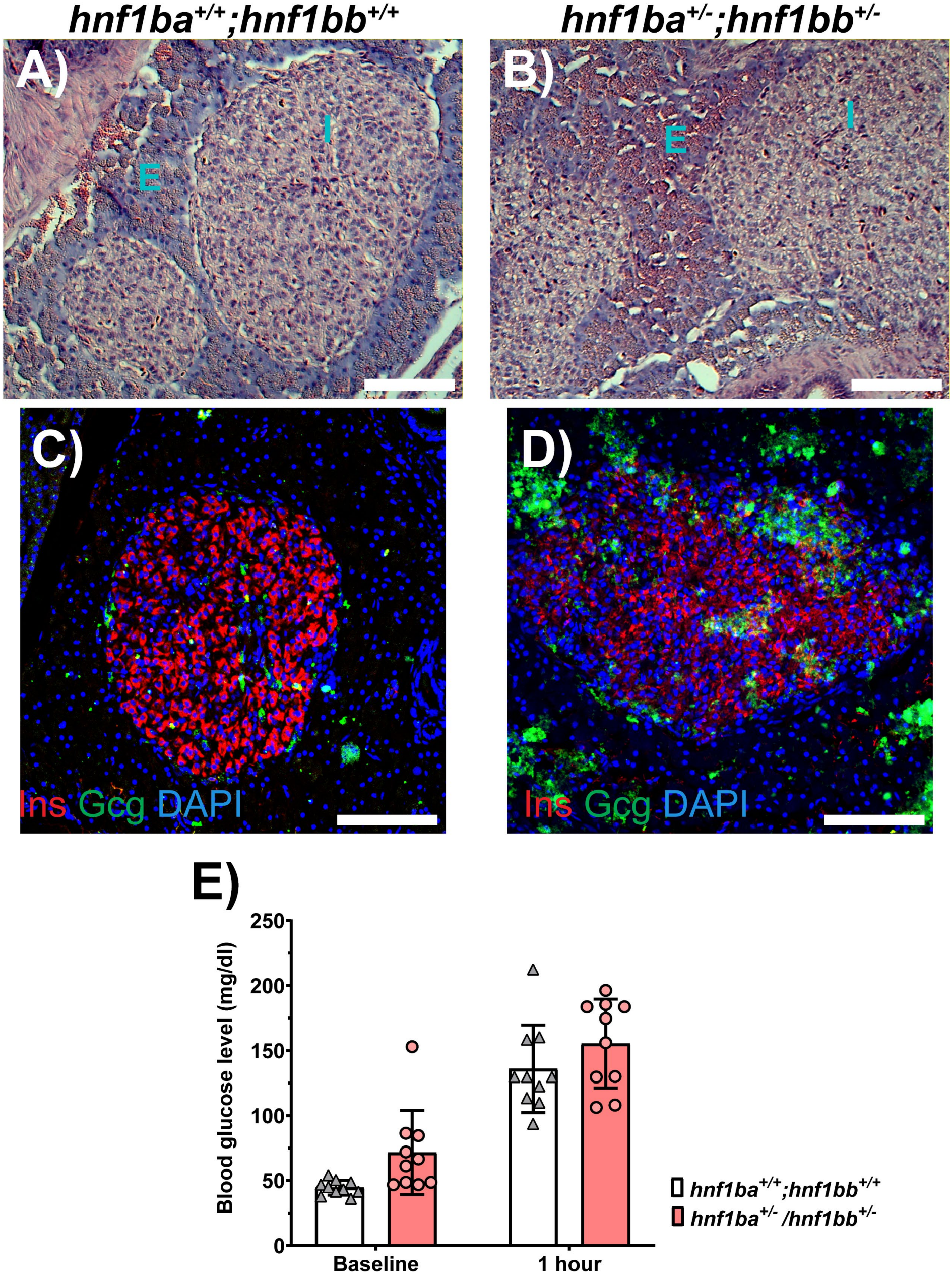
Characterisation of pancreas morphology and blood glucose levels in *hnf1b* double heterozygous zebrafish. **(A–B)** Haematoxylin and eosin (H&E) staining of pancreas sections from 6-month-old **(A)** wild-type and **(B)** *hnf1b* double heterozygous (*hnf1ba^+/-^;hnf1bb^+/-^*) zebrafish (n=5). The endocrine islet is indicated by I, and exocrine cells are indicated by E. **(C–D)** Immunostaining for Insulin-positive β-cells (red) and Glucagon-positive α-cells (green) in pancreas sections from **(C)** wild-type and **(D)** *hnf1b* double heterozygous zebrafish (n=5). DAPI (blue) was used for nuclear staining. Scale bar: 100 µm. **(E)** Blood glucose measurements in wild-type and *hnf1b* double heterozygous zebrafish. Data are presented as mean ± SD. Statistical analysis was performed using the Welch t-test.

In wild-type zebrafish, the pancreas exhibited a compact and well-organised structure in which the endocrine and exocrine regions were clearly separated. Endocrine cells formed discrete clusters within the pancreatic tissue, and the surrounding exocrine tissue displayed a dense and uniform cellular organisation (Fig. 5A). Conversely, pancreas from double heterozygous *hnf1b* mutants showed mildly disorganised tissue structure, with reduced clarity of the boundaries between endocrine and exocrine regions. The pancreatic tissue also appeared more loosely arranged, and small vacuole-like structures were observed within the endocrine islet (Fig. 5B).

Further examination of endocrine cell organisation was performed on pancreas sections immunostained for insulin and glucagon to visualise β-cells and α-cells, respectively. In wild-type zebrafish, insulin-positive β-cells formed well-defined clusters with clearly discernible cellular boundaries. Glucagon-positive α-cells were fewer but evidently identifiable, and both hormone signals were confined to discrete cells within the islet. The distribution of insulin and glucagon signals was coherent and consistent with normal endocrine organisation (Fig. 5C). However, pancreas sections from *hnf1b* double heterozygous mutants displayed a more disorganised endocrine structure. Insulin staining appeared less sharply defined and more diffuse than in wild-type tissue, with poorly resolved cellular boundaries and partially overlapping signals between adjacent cells (Fig. 5D). Similarly, glucagon staining was detectable in the mutant pancreas but lacked clear cellular localisation, making it difficult to assign hormone expression to individual cells.

Finally, to determine if these structural changes were associated with metabolic imbalance, blood glucose levels were measured in wild-type and double-heterozygous zebrafish. Double-heterozygous animals exhibited elevated blood glucose levels at baseline and at 1 hour post-feeding compared with wild-type controls. However, these differences did not reach statistical significance due to high inter-individual variability (adjusted p-value = 0.0543 at baseline) (Fig. 5E).

## Discussion

In this study, we investigated the impact of HNF1B loss on disease onset by developing zebrafish models with targeted disruption of the *hnf1b* paralogous genes. Heterozygous mutants (*hnf1ba^+/-^* and *hnf1bb^+/-^*) showed no apparent morphological abnormalities compared with wild-type controls, except for a modest elevation in fasting blood glucose levels in 6-month-old *hnf1ba^+/-^* adults. These findings suggest that heterozygous individuals do not exhibit a phenotype due to the presence of a wild-type allele. In addition, functional redundancy between the two hnf1b paralogs may partially compensate for the loss of a single allele, thereby buffering against the development of a more pronounced disease phenotype. In comparison, homozygous disruption resulted in pronounced developmental defects with distinct severities. *hnf1ba^-/-^* larvae developed severe morphological abnormalities from 3 dpf and rarely survived beyond 5 dpf, while *hnf1bb^-/-^* larvae survived beyond 5 dpf, with defects emerging later, from approximately 4 dpf.

The severe phenotypes observed in *hnf1ba^-/-^* larvae are consistent with the broad developmental expression of *hnf1ba*. Single-cell RNA sequencing data indicate that at 10 hpf, *hnf1ba* is expressed across multiple tissues, including cranial–pharyngeal and cardiac mesoderm, pronephric progenitors, and neural populations ^24,25,27^. This widespread expression could explain the multisystemic defects, impaired locomotion, and early lethality observed in these mutants. In addition, *hnf1ba* expression peaks in anterior, ventral, and posterior endoderm and persists at later stages in endoderm-derived tissues such as hepatopancreatic progenitors, intestine, and pronephros ^24,25,27^. The absence of a swim bladder in *hnf1ba^-/-^* larvae likely reflects disruption of endodermal tissues in which *hnf1ba* is normally expressed ^10,17^. Meanwhile, the delayed onset and reduced severity of phenotypes in *hnf1bb^-/-^* larvae correlate with generally low *hnf1bb* expression across multiple tissues. Although detectable during early embryogenesis (6 hpf), *hnf1bb* expression remains low at later stages in a range of mesodermal, endodermal, and hematopoietic lineages, while being strongly enriched in pronephric progenitors ^24,25,27^. This restricted expression pattern possibly limits compensation for *hnf1ba* loss, consistent with the milder phenotypes observed in *hnf1bb^-/-^* larvae.

Analysis of pancreatic morphology revealed marked phenotypic heterogeneity. While a small subset of *hnf1ba^-/-^* larvae exhibited pancreatic structures comparable to wild-type controls, the majority showed a pronounced reduction or complete absence of both endocrine and exocrine cell populations, accompanied by reduced numbers of insulin- and glucagon-producing cells. Accordingly, *hnf1ba^-/-^* larvae at 96 hpf displayed significantly elevated glucose and triglyceride levels. These metabolic abnormalities are likely a consequence of pancreatic underdevelopment, reflecting impaired insulin secretion and reduced production of digestive enzymes required for lipid metabolism ^28,29^. Grey retinal spots in a subset of *hnf1ba^-/-^* larvae may reflect secondary effects of chronic hyperglycaemia, as reported in diabetic *pdx1*-knockout zebrafish ^30^. Conversely, *hnf1bb^-/-^* larvae exhibited a milder pancreatic phenotype, characterised by partial reductions in endocrine cell populations with preservation of isl1-positive cells. Nkx6.1-, Insulin-, and Glucagon-positive cells were reduced but not absent, and glucose levels measured at 120 hpf were lower than those of wild-type controls, supporting a contributory, but non-essential role for hnf1bb in pancreatic development and metabolic regulation. The milder pancreatic phenotype observed in *hnf1bb* mutants may, at least in part, result from weaker pancreatic expression of *hnf1bb* compared with *hnf1ba*, as shown by in situ hybridisation.

A comparable HNF1B frameshift mutation (c.46del; p.Leu16fs) has been reported in an HNF1B-MODY patient, where imaging revealed agenesis of the pancreatic head and tail in the absence of diabetes. While familial genetic testing was not performed, the lack of renal or metabolic abnormalities in the patient suggests a possible de novo mutation. Early-onset kidney abnormalities in two of her offspring further highlight the variable clinical presentation associated with HNF1B mutations ^31^.

Quantitative real-time PCR was performed on pooled whole-larvae samples from wild-type, *hnf1ba^-/-^*, and *hnf1bb^-/-^* genotypes to confirm gene expression changes indicated by immunohistochemistry. Because the analyses were performed on whole larvae, these changes cannot be attributed specifically to pancreatic tissue. The genes selected are involved in multiple stages of pancreatic development and in regulatory pathways governing islet lineage commitment. For *hnf1ba^-/-^* mutants, RNA was isolated from pooled larvae at 96 hpf. At this stage, most analysed genes showed increased expression relative to wild-type controls. After FDR correction, *sox17*, both *hnf1b* paralogs, and *nkx6.1* were significantly upregulated, whereas *pdx1*, *ptf1a*, and *hnf4a* were significantly downregulated. The upregulation of multiple transcription factors may represent adaptive transcriptional responses to *hnf1ba* loss. Among these, *sox17*, an upstream regulator of *hnf1b*, showed the highest fold increase in expression ^32^. In zebrafish, *sox17* is first detected at approximately 6 hpf in ventral and dorsal endoderm, before expanding to anterior and posterior endoderm by 10 hpf ^27^. Given its role in endoderm formation and regulation of Wnt signalling components, elevated *sox17* expression may contribute to the dysregulation of downstream pancreatic genes ^33–37^. Furthermore, during pancreatic development, *Hnf1b* is expressed from early foregut endoderm stages onward and is required for pancreatic progenitor expansion, whereas *Nkx6.1* expression is initiated later in the budding endoderm and plays an important role in endocrine pancreas specification ^8^. The increased expression of *hnf1b* paralogs and *nkx6.1* in *hnf1ba^-/-^* larvae may therefore represent compensatory mechanisms in response to impaired pancreatic development.

On the other hand, the significant reduction of *pdx1*, *ptf1a*, and *hnf4a* expression is expected to have profound consequences for pancreatic organogenesis. Despite being only weakly expressed in mature β-cells, HNF1B plays a central role in regulating transcriptional programs critical for pancreatic development ^4,8,9^. Early in development, Hnf1b activates *Onecut1*, a regulatory relationship described in a mouse model ^38^. In zebrafish, *onecut1* expression becomes detectable at approximately 13 hpf, shortly after *hnf1b*, and is enriched in the liver–pancreas endoderm ^24,25^. Together, Hnf1b and Onecut1 promote activation of *Pdx1*, which emerges shortly thereafter (∼14 hpf in zebrafish) and functions as a central regulator of pancreatic progenitor differentiation ^37,38^. *Ptf1a*, which appears later (∼30 hpf in zebrafish), is a key determinant of exocrine cell fate and has been proposed as a direct transcriptional target of Hnf1b ^11,39^. In line with this regulatory hierarchy, loss of *pdx1* and *ptf1a* arrests pancreatic development in mice and disrupts endocrine and exocrine lineage specification in zebrafish, closely resembling the phenotype observed in our *hnf1ba^-/-^* larvae ^40–44^.

In parallel, changes in *hnf4a* expression are expected, given its regulatory coupling with hnf1b and overlapping expression with *hnf1ba* during zebrafish development ^24,25^. Mouse studies have shown that *Hnf4a* contains a functional Hnf1b binding site and is directly regulated by Hnf1b in the visceral endoderm. Loss of either gene results in embryonic lethality, underscoring their tightly linked developmental roles ^12,13,45^. Thus, reduced *hnf4a* expression in *hnf1ba^-/-^* larvae may exacerbate the severity of the phenotype. *hnf1a* expression remained unchanged, reflecting its more limited contribution during early embryogenesis ^46–48^.

Consequently, hormone-encoding genes also showed significant expression changes in *hnf1ba^-/-^* larvae. *sst2, ins*, and *gcgb* were significantly reduced, whereas the paralogs *insb* and *gcga* were increased. In zebrafish, many endocrine hormones, including insulin, glucagon, and somatostatin, are encoded by multiple paralogs as a consequence of genome duplication ^14^. For insulin, *ins*, which is predominantly expressed in pancreatic endocrine cells, was significantly reduced, consistent with endocrine cell loss. *insb*, which is expressed more broadly across endodermal and neural tissues, was elevated, supporting non-redundant paralog functions ^24,25^. A similar trend was observed for glucagon paralogs. While *gcgb*, which is restricted to pancreatic endocrine cells, was significantly reduced, *gcga* expression was increased. Both paralogs encode glucagon and glucagon-like peptide-1 (GLP-1). *gcga* additionally encodes glucagon-like peptide-2 (GLP-2) and is expressed across multiple tissues, including gut, muscle, and endocrine cells ^24,25,49^. Overall, these results indicate that the increased expression of broadly expressed paralogs reflects an indirect response to endocrine hormone deficiency outside the pancreas. Zebrafish possess five somatostatin paralogs, of which *sst1.1* is considered the functional ortholog of human somatostatin and is expressed in both the central nervous system and pancreas ^50,51^. In this study, we analysed *sst2*, which is predominantly expressed in the pancreas, and observed a marked reduction in expression in *hnf1ba^-/-^* larvae, further supporting impaired endocrine differentiation in these mutants.

Given the milder and delayed phenotype of *hnf1bb^-/-^* larvae, qPCR analyses of pooled whole-larvae samples were performed at 120 hpf to account for the slower progression of disease phenotype. At this stage, approximately half of the analysed genes showed reduced expression, while the remainder were increased relative to wild-type controls. As these analyses were conducted on whole larvae, the observed expression changes may reflect contributions from multiple tissues rather than from the pancreas alone. Following FDR correction, *nkx6.1* was the only gene significantly upregulated, with *neurod1*, *ptf1a*, *isl1a*, *pax6b*, *hnf4a*, *onecut1*, and *pdx1* showing significant downregulation. The upregulation of *nkx6.1* and the reduction of *ptf1a*, *hnf4a*, and *pdx1* parallel the transcriptional changes observed in *hnf1ba^-/-^* larvae, indicating a shared disruption of pancreatic regulatory pathways. The significant downregulation of *neurod1*, *isl1a*, *pax6b*, and *onecut1,* however, was specific to *hnf1bb^-/-^* larvae and was not observed in *hnf1ba^-/-^* mutants. The absence of such a reduction in *hnf1ba^-/-^* mutants suggests that the two paralogs may differentially regulate these genes depending on developmental stage or cellular context. This distinction is particularly relevant given that *hnf1bb* mutants were analysed at a later stage, when endocrine differentiation programs are more advanced.

Reduced *onecut1* expression in *hnf1bb^-/-^* mutants suggests that hnf1bb may also contribute to its regulation. In turn, reduced expression of *neurod1*, *isl1a*, and *pax6b* reflects disruption of this shared endocrine regulatory network. *neurod1* expression is initiated at approximately 14 hpf and is followed by activation of transcription factors required for endocrine lineage specification and terminal differentiation, including *isl1a*, *pax6b*, *nkx2.2*, *nkx6.1*, and *nkx6.2* ^52,53^. The selective downregulation of these factors in *hnf1bb^-/-^* larvae, therefore, indicates impaired endocrine differentiation and/or maintenance of endocrine cell identity. At the level of hormone expression, changes in *hnf1bb^-/-^* mutants were more modest than those observed in *hnf1ba^-/-^* mutants. Among the analysed genes, only the glucagon paralogs *gcga* and *gcgb* were significantly upregulated. This increase in glucagon paralog expression may represent a compensatory transcriptional response to the reduced glucose levels observed in *hnf1bb^-/-^* larvae.

Finally, due to the early expression of *hnf1b* paralogs in several tissues, including the developing pancreas, and because the zebrafish pancreas shares structural features with the human pancreas, it was of interest to determine whether partial loss of *hnf1b* paralogs affected pancreatic morphology ^24,25,54,55^. Pancreatic morphology was therefore examined in adult double-heterozygous (*hnf1ba^+/-^;hnf1bb^+/-^*) mutants. These mutants exhibited disorganised pancreatic tissue, with dispersed vacuole-like structures within the islet and reduced separation between endocrine and exocrine cell populations, indicating a role for hnf1b in maintaining pancreatic tissue organisation. Immunohistochemistry also showed a more diffuse distribution of Insulin- and Glucagon-positive cells compared with the well-defined clusters observed in wild-type islets. Mutants showed a trend toward higher blood glucose levels, but the difference was not statistically significant, indicating that partial loss of hnf1b does not cause hyperglycaemia under basal conditions. Functional defects in glucose regulation may become more apparent under metabolic stress or at later developmental stages.

In conclusion, our findings demonstrate that *hnf1ba* paralog plays a critical role in zebrafish organogenesis. Loss of *hnf1ba* disrupts pancreatic development by reducing the expression of master regulatory genes, including *hnf4a*, *pdx1*, and *ptf1a*. In contrast, *hnf1bb* deficiency results in milder phenotypes but is still associated with reduced expression of genes required for pancreatic specification, leading to a smaller endocrine cell population. Finally, double heterozygous (*hnf1ba^+/-^;hnf1bb^+/-^*) mutants display a distinct pancreatic phenotype, highlighting for the first time a novel model to study how combined *hnf1b* dosage reduction affects pancreatic architecture, warranting further investigation.

## Methods

### Zebrafish lines and maintenance

Zebrafish (*Danio rerio*) were housed in the animal facilities at the Department of Biological Sciences, University of Bergen, under standard laboratory conditions ^56^. Two distinct zebrafish strains, AB and Tübingen, were used in the study. The AB Zebrafish line was a transgenic line with Green Fluorescent Protein (GFP) referred to as Tg(wt1b:EGFP), exhibiting GFP expression in the exocrine pancreas and kidneys, as described in Perner, et al. ^57^. For experiments involving procedures such as fin-clip, zebrafish were first anaesthetised using tricaine methanesulfonate (MS-222) at a concentration of 164 mg/L. In experiments where the desired endpoint was euthanasia, zebrafish were exposed to an overdose of MS-222 (328 mg/L) and then placed on ice prior to subsequent analysis.

### Generation of mutant zebrafish lines

For CRISPR-Cas9 applications, single-guide RNAs (sgRNAs) targeting *hnf1ba* or *hnf1bb* were designed using multiple tools (CHOPCHOP, Benchling, CRISPRscan, IDT, and CRISPOR) (Supplementary Table S1). The sgRNAs synthesis adhered to the methodology outlined by Gagnon, et al. ^58^ using the MEGAscript SP6 Transcription Kit (Invitrogen). Afterwards, Tg(wt1b:EGFP) one-cell stage embryos were microinjected with a solution composed of sgRNA (200 ng/µl), Cas9 protein (600 ng/µl) and potassium chloride (300 mM), following the procedure described in Abdelrahman, et al. ^59^. 96 hours post-fertilisation (96 hpf), 20 embryos were retrieved from the experimental cohort and screened for genetic mutations. After three months, *hnf1ba* and *hnf1bb* F0 founders were each outcrossed to wild-type Tübingen zebrafish (*hnf1ba^+/+^;hnf1bb^+/+^*) to generate heterozygous *hnf1ba^+/-^ and hnf1bb^+/-^* F1 animals, which were confirmed by genotyping. F1 fish were subsequently incrossed to produce an F2 generation segregating the expected *hnf1ba* (+/+, +/-, -/-) and *hnf1bb* (+/+, +/-, -/-) genotypes. To establish separate mutant lines, heterozygous carriers were maintained through subsequent generations. To generate double-heterozygous fish, *hnf1ba^+/-^* animals from the F4 generation were crossed with *hnf1bb^+/-^* animals from the F3 generation, resulting in *hnf1ba^+/-^;hnf1bb^+/-^* offspring.

Genotyping was performed using genomic DNA isolated from tail-fin clips or whole embryos following a standard protocol. PCR products were analysed by T7 Endonuclease I assay, restriction enzyme digestion (BstNI or BglI/BstCI), Sanger sequencing and amplicon sequencing using the Illumina MiSeq platform (Genewiz). Primer sequences used for genotyping are listed in Supplementary Table S1.

### Glucose measurements and biochemical assays

Glucose assessments were performed in 6-month-old zebrafish of the following genotypes: *hnf1ba^+/-^*, *hnf1bb^+/-^*, double heterozygous (*hnf1ba^+/-^;hnf1bb^+/-^*) and wild-type controls (*hnf1ba^+/+^;hnf1bb^+/+^*), including both males and females. Blood glucose measurements were conducted according to the protocol described by Eames, et al. ^60^ for whole-blood collection. Prior to glucose measurements, zebrafish were fasted for two days. Blood samples were collected at defined time points: baseline (pre-feeding), 1 hour and 4 hours post-feeding. Fish were weighed after blood collection to confirm comparable body-weight distributions between groups. For double heterozygous zebrafish, blood glucose was measured only at baseline and 1 hour post-feeding.

Additionally, biochemical assays were performed on pooled zebrafish larvae. Pools consisted of wild-type (n = 60) and *hnf1ba^-/-^* (n = 60) larvae collected at 96 hpf, as well as wild-type (n = 60) and *hnf1bb^-/-^* (n = 60) larvae collected at 120 hpf. Each larval pool, supplemented with 100 μl of phosphate-buffered saline (PBS), underwent homogenisation procedures using ceramic spheres and a Precellys 24 homogeniser, followed by centrifugation at 5000x g for 5 minutes at 4°C. The resulting supernatants were then used to determine glucose and triglyceride levels using Pentra 400 system (HORIBA).

### Whole-mount in situ hybridisation

Whole-mount RNA fluorescence in situ hybridisation (RNA-FISH) was performed using the Hybridisation Chain Reaction (HCR) kit from Molecular Instruments, following the protocol described by Ibarra-García-Padilla, et al. ^61^. HCR probe sets for *hnf1ba* and *hnf1bb* were custom-designed by Molecular Instruments using accession numbers NM_131880.3 and NM_194372.3, respectively. The probe sets were specifically designed to avoid cross-reactivity, ensuring that each probe only recognises its corresponding paralogue.

To ensure transparency in imaging, embryos older than 22 hpf were treated with 0.003% 1-phenyl-2-thiourea (PTU) (Thermo Scientific, 207250050) to inhibit pigmentation. Zebrafish larvae (96 hpf) were collected and fixed in 4% paraformaldehyde (PFA) (Electron Microscopy Sciences, 15714-S) at 4°C for 24 hours, followed by PBS washes to stop fixation. Samples were then dehydrated twice in 100% methanol for 10 minutes each and stored at −20°C until further use. Before hybridisation, larvae were gradually rehydrated through a series of graded methanol/PBST washes (75% MeOH/25% PBST, 50% MeOH/50% PBST, and 25% MeOH/75% PBST), each for 5 minutes. Larvae were washed twice in PBST, permeabilised with 10 µg/mL proteinase K for 40 minutes, then washed three times in PBST. Following permeabilisation, larvae were post-fixed in 4% PFA and subsequently washed five times in PBST.

Pre-hybridisation was performed at 37 °C in probe hybridisation buffer, followed by overnight incubation at 37 °C with 2 pmol of each HCR probe set (*hnf1ba* and *hnf1bb*) in the same buffer. Excess probes were removed with four 15-minute washes in probe wash buffer at 37 °C, followed by two 5-minute washes in 5× SSCT (Saline-Sodium Citrate with 0.1% Tween-20) at room temperature. Signal amplification was performed using HCR hairpins. Hairpins h1 and h2 were snap-cooled in separate tubes (95 °C for 90 seconds, then cooled to room temperature for 30 minutes), mixed in amplification buffer, and incubated with larvae overnight at room temperature in the dark. Excess hairpins were removed with five washes in 5× SSCT and three in PBST. Larvae were stored at 4 °C, protected from light, mounted in ProLong Mounting Medium (Invitrogen, P36981), and imaged using a confocal microscope (Olympus FV3000).

#### Whole-mount immunohistochemistry

For whole-mount immunohistochemistry (IHC), 4-day-old zebrafish larvae (wild-type: n=15, *hnf1ba^-/-^*: n=15 and *hnf1bb^-/-^*: n=15) were fixed overnight in 4% paraformaldehyde (PFA) at 4°C. Post-fixation, a blocking step was executed for 1 hour at room temperature, using PBS-E (PBS containing 1% ECOSURF EH-9) supplemented with 1% Casein blocking buffer (Sigma-Aldrich).

Larvae were incubated overnight at 4°C with primary antibodies against Insulin (1:100, GeneTex, GTX128490), Glucagon (1:100, Sigma-Aldrich, G2654), Pax6 (1:100, BioLegend, 901302), Islet-1 (1:50, DSHB, 39.4D5), Nkx6.1 (1:50, DSHB, F55A12), and CpA (1:100, Rockland, 200-4152), diluted in PBS-E containing 1% Casein blocking buffer. Post-wash with PBS-E, larvae were incubated overnight at 4°C with anti-mouse Alexa Fluor Plus 555 and anti-rabbit Alexa Fluor Plus 647 secondary antibodies (1:200, Invitrogen), diluted in PBS-E containing 1% Casein blocking buffer. After a final wash, the larvae were mounted with ProLong Mounting Medium containing NucBlue (DAPI) (Invitrogen, P36981) and imaged using an Olympus FV3000 confocal microscope.

### RNA isolation, cDNA synthesis and quantitative PCR

RNA was extracted using the RNeasy Mini Kit (QIAGEN) from pools of 25 larvae per genotype. For the *hnf1ba* experiment, wild-type and *hnf1ba^-/-^* larvae were collected at 96 hpf, while for the *hnf1bb* experiment, wild-type and *hnf1bb^-/-^* larvae were collected at 120 hpf. The quality of the isolated RNA was assessed using the Agilent 2100 Bioanalyzer and the Agilent RNA 6000 Nano Kit, and a total of 1.2 µg was used for cDNA synthesis using the SuperScript III Reverse Transcriptase kit (Invitrogen). RT-qPCR analysis was performed using iTaq Universal SYBR Green Supermix (Bio-Rad). Primers used in the RT-qPCR reaction are presented in Supplementary Table S2. A range of 90-110% primer efficiency was considered optimal for use in the RT-qPCR experiments.

### Paraffin embedding and section IHC

Pancreases from adult zebrafish (6 months old) of the following genotypes: *hnf1ba^+/+^;hnf1bb^+/+^* (wild-type) and *hnf1ba^+/-^;hnf1bb^+/-^* (double-heterozygous) were dissected as shown in Supplementary Movie S2. Tissues were fixed overnight in 4% PFA at 4°C, rinsed in PBS, dehydrated through a graded ethanol series, cleared in xylene and embedded in paraffin. Samples were sectioned at 5 µm and stained with haematoxylin and eosin (H&E) using a standard protocol.

For IHC, sections were deparaffinized with Histo-Clear II (National Diagnostics) and rehydrated through a graded ethanol series according to a standard protocol. Sections were washed in PBS and permeabilised with 0.5% ECOSURF EH-9 in PBS (PBS-E). Sections were incubated overnight at room temperature with primary antibodies against Insulin (1:100, GeneTex, GTX128490) and Glucagon (1:100, Sigma-Aldrich, G2654) diluted in PBS-E containing 1% Casein blocking buffer. After washing, sections were incubated for 2 h at room temperature with anti-mouse Alexa Fluor Plus 555 and anti-rabbit Alexa Fluor Plus 647 secondary antibodies. Sections were then mounted with ProLong mounting medium containing NucBlue (DAPI) and imaged using an Olympus FV3000 confocal microscope.

### Statistical analysis

Statistical analyses were performed using GraphPad Prism (v11). Comparisons between wild-type and *hnf1b* mutant larvae were performed using unpaired two-tailed Welch’s t-tests. For analyses involving three groups, Welch’s ANOVA followed by Dunnett’s T3 multiple comparisons test was used. For analyses involving single comparisons, p < 0.05 was used as the significance threshold. For gene expression analyses involving multiple genes, p-values were adjusted using false discovery rate (FDR) correction with the two-stage step-up method of Benjamini, Krieger, and Yekutieli (Q ≤ 0.1) ^26^.

## Ethics Statement

The animal study was approved by the Norwegian Food Safety Authority (FOTS ID: 25543). All procedures were conducted in accordance with relevant guidelines and regulations.

## Acknowledgements

We thank Sian K. Phillips and Diep M. Ellertsen for care of the zebrafish in our facility. We also thank Prof. Jon Vidar Helvik’s group for access to microscopy equipment. We acknowledge the infrastructure provided by the Marine Developmental Biology group at the University of Bergen.

## Author contributions

L.B. and S.E. conceived and led the project, contributed to experimental planning, supervised the study, and revised the manuscript. E.K.M. planned and performed the majority of the experimental work (CRISPR-Cas9 mutagenesis, genotyping, in situ hybridisation, immunohistochemistry, qPCR) and drafted the manuscript. E.D. contributed to experimental planning, protocol set-up, and troubleshooting as technical staff. R.H. performed CRISPR microinjection for the hnf1ba line. O.F.K. optimised a subset of qPCR primers. C.H.N. performed Pentra biochemical analysis (glucose and triglyceride measurements) of zebrafish larvae. F.I. edited the supplementary videos. All authors reviewed and approved the final manuscript.

## Data availability

All data generated or analysed during this study are included in this article and its Supplementary Information. Raw imaging and gene expression data are available from the corresponding author upon reasonable request.

