## Supplementary Material for "Loss of HNF1B perturbs pancreatic hormone expression and cell types in a zebrafish model"

### SUPPLEMENTARY DATA

#### Supplementary Material;

- Supplementary Table S1. PCR primers and sgRNA
- Supplementary Table S2. Compilation of qPCR primer sequences.
- Supplementary Movie S1. Morphology of 4 days post fertilisation (4 dpf) zebrafish larvae.
- Supplementary Movie S2. Dissection of adult zebrafish pancreas.
- Supplementary Table S3. Blood glucose levels (mg/dL) at different time points.
- Supplementary Figure S1. The Tg(wt1b:EGFP) line was used to enable the observation of the exocrine pancreas in 96 hpf larvae.
- Supplementary Figure S2. In situ hybridisation of hnf1b paralogs in 96 hpf wild-type larvae.
- Supplementary Figure S3. Transcription factors involved in pancreatic development that show no significant expression changes following loss of hnf1b paralogs.

#### Supplementary Table S1. PCR primers and sgRNA

| Primers | Sequence |
| --- | --- |
| *hnf1ba*_F | 5’-CGCATTTCCCTCTCTAGACC-3’ |
| *hnf1ba*_R | 5’-GCTCTTTGAGAATTGGCGGT-3’ |
| *hnf1bb*_F1 | 5’-CCAAGTTGACATCGCTTCAG-3’ |
| *hnf1bb*_F2 | 5’-CACGAAGGATGTCCTGGC-3’ |
| *hnf1bb*_R | 5’-CTTCATCACCGGACAGTTTTC-3’ |
| **sgRNA primer** | **Sequence** |
| *hnf1ba*-sgRNA | 5’atttaggtgacactataGGTAACTCCAGAGTCCAACAgttttagagctagaaatagcaag-3’ |
| *hnf1bb-sgRNA* | 5’atttaggtgacactataGGCGAAGGATGTCCTGGTCCgttttagagctagaaatagcaag-3’ |

**Supplementary Table S2. Compilation of qPCR primer sequences.**

| Gene | Ensembl transcript accession number | Oligo Name | Sequence 5' - 3' |
| --- | --- | --- | --- |
| *gcga* | ENSDART00000160085.2 | gcga-203_ex3/4_F | CGCTAAGAGAAATGGTGG |
| | | gcga-203_ex3/4_R | GGGTTGTCCGGATTTTAG |
| *gcgb* | ENSDART00000137426.2 | gcgb-201_ex3/4_F | CTCTAAGAGGAGTGGAGTCCC |
| | | gcgb-201_ex3/4_R | GGTCTGAAGAATCCTCATCG |
| *foxa3* | ENSDART00000010813.9 | foxa3_201_1_ex1/2_F | CTACAGTGAGGCAAATGAGATG |
| | | foxa3_201_1_ex1/2_R | GCTGCTGTTGAGACCTGC |
| *hnf1a* | ENSDART00000018862.9 | hnf1a_201_ex3/4_F | AGGAGTGCAACAGAGCGG |
| | | hnf1a_201_ex3/4_R | AAATGCCTCCTCTTTACGCC |
| *hnf1ba* | ENSDART00000144138.3 | hnf1ba-201_ex2/3_F | GAATCAGTCGCACCTGTCG |
| | | hnf1ba-201_ex2/3_R | GGCCTGGTTGAATTGTCG |
| *hnf1bb* | ENSDART00000177616.2 | hnf1bb-202_ex1/2_F | ATCGCATGCTGTCAGAGG |
| | | hnf1bb-202_ex1/2_R | CTCTTTTGGCGGTCTTCATC |
| *hnf4a* | ENSDART00000145426.3 | hnf4a_206 _ex1/2_F | CAGACTATAGCGAGGCCTTG |
| | | hnf4a_206 _ex1/2_R | CTTGTGGTGAGGAGTCTGTG |
| *ins* | ENSDART00000181413.1 | ins_201_1_ex2/3_F | CTTTATCTGGTCTGTGGCCC |
| | | ins_201_1_ex2/3_R | GGAGGAAGGAAACCCAGAAG |
| *insb* | ENSDART00000145502.3 | insb_203_2_ex4/5_F | GAGACCTTGCTGGCTTTGC |
| | | insb_203_2_ex4/5_R | CCCTCTTCATCTTCATCACCTTC |
| *isl1a* | ENSDART00000010896.6 | islet-1a_201_ex3/4_F | CCTTTACAAATGGCAGCAG |
| | | islet-1a_201_ex3/4_R | GGTTGTTTTCTCAGGTTGC |
| *neurod1* | ENSDART00000011837.6 | neurod1_201_ex1/2_F | GCCACACTAGACTTCAATCC |
| | | neurod1_201_ex1/2_R | CGTCATGTCGGAACTCTAG |
| *nkx2.2a* | ENSDART00000081396.5 | nkx2.2a_201_ex2/3_F | AGGAAGATACGGAGGGTTCTG |
| | | nkx2.2a_201_ex2/3_R | GGACAGGCCGTGTAATGAG |
| *nkx6.1* | ENSDART00000029874.6 | nkx6.1_201_3_ex2/3_F | CAGAGAGTCAAGTCAAGGTGTG |
| | | nkx6.1_201_3_ex2/3_R | GCCTCTCGGTTTCTGAATC |
| *nkx6.2* | ENSDART00000163847.2 | nkx6.2_201_1_ex2/3_F | GAGAGCCAAGTCAAGGTTTG |
| | | nkx6.2_201_1_ex2/3_R | GCTCTCCTTCATCTTCTCCG |
| *pax6b* | ENSDART00000145946.4 | pax6b_202_ex9/10_F | CAACCCACCACACCTGTGTC |
| | | pax6b_202_ex9/10_R | GTTGTTGGCCATAGTGAAGCTG |
| *pdx1* | ENSDART00000191975.1 | pdx1_201_1_ex1/2_F | ACTCTCTGGACCTCTGCGG |
| | | pdx1_201_1_ex1/2_R | ACCATATAAGGGCCTGTCCAC |
| *ptf1a* | ENSDART00000021987.6 | ptf1a_201_3_ex1/2_F | CACCGAGGAACAAGATCC |
| | | ptf1a_201_3_ex1/2_R | TGAAAGAGAGTGTCCTGCG |

| | | | |
|---|---|---|---|
| *onecut1* | ENSDART00000010177.6 | onecut1_201_3_ex1/2_F | CAGGTGAGAGAACAA-TAGCGTG |
| | | onecut1_201_3_ex1/2_R | GCTGGACATCGGTGAAGAC |
| *sst2* | ENSDART00000014020.6 | sst2_201_ex1/2_F | TGCGGATGAAGAGATACC |
| | | sst2_201_ex1/2_R | TCTCATAAGCTCCAGTCCAC |
| *sox17* | ENSDART00000167433.3 | sox17_201_ex1/2_F | CGCTCTCAGACTCCAAATC |
| | | sox17_201_ex1/2_R | GCTTTCCATGACTTACCAAG |
| *tmem50a* | ENSDART00000019774.7 | tmem50a_203_ex4/5_F | CTTGGGACAAACAGGTGC |
| | | tmem50a_203_ex4/5_R | CCACATAGAGGCGATGAGAG |
| *uba52* | ENSDART00000060745.5 | uba52_201_ex4/5_F | CGAGCCTTCTCTCCGTCAGT |
| | | uba52_201_ex4/5_R | TTGTTGGTGTGTCCGCACTT |

**Supplementary Movie S1. Morphology of 4 days post fertilisation (4 dpf) zebrafish larvae.** Representative $hnf1ba^{+/+};hnf1bb^{+/+}$ (wild-type), $hnf1ba^{-/-};hnf1bb^{+/+}$ (homozygous *hnf1ba*), and $hnf1ba^{+/+};hnf1bb^{-/-}$ (homozygous *hnf1bb*) larvae were filmed at 4 dpf to illustrate the observed phenotypes, including enlarged yolk sac, pericardial oedema, and differences in heart activity. The video is available on Figshare at: https://doi.org/10.6084/m9.figshare.34700880.

**Supplementary Movie S2. Dissection of adult zebrafish pancreas.**

Pancreases from adult zebrafish (6 months old) of the following genotypes, $hnf1ba^{+/+};hnf1bb^{+/+}$ (wild-type) and $hnf1ba^{+/-};hnf1bb^{+/-}$ (double heterozygous), were dissected as shown. The video is available on Figshare at https://doi.org/10.6084/m9.figshare.34700721.

**Supplementary Table S3. Blood glucose levels (mg/dL) at different time points.** Glucose levels in 6-month-old zebrafish derived from $hnf1ba^{+/+}$ and $hnf1ba^{+/-}$. Each time point represents the mean of 8 biological readings (corresponding to one reading per zebrafish) ± standard deviation (SD). The data points were collected at baseline (prior to feeding) and at intervals of 30 minutes, 1 hour and 4 hours post-feeding.

| Genotype | Baseline (mean ± SD) | n | 1 h (mean ± SD) | n | 4 h (mean ± SD) | n |
|---|---|---|---|---|---|---|
| $hnf1ba^{+/+}$; $hnf1bb^{+/+}$ | 37.39 ± 7.45 | 22 | 150.22 ± 61.75 | 22 | 78.17 ± 29.93 | 14 |
| $hnf1ba^{+/-}$ | 50.68 ± 18.12 | 13 | 126.00 ± 52.94 | 13 | 86.26 ± 24.97 | 13 |
| $hnf1bb^{+/-}$ | 34.46 ± 4.46 | 7 | 144.45 ± 52.91 | 8 | 53.55 ± 19.71 | 8 |

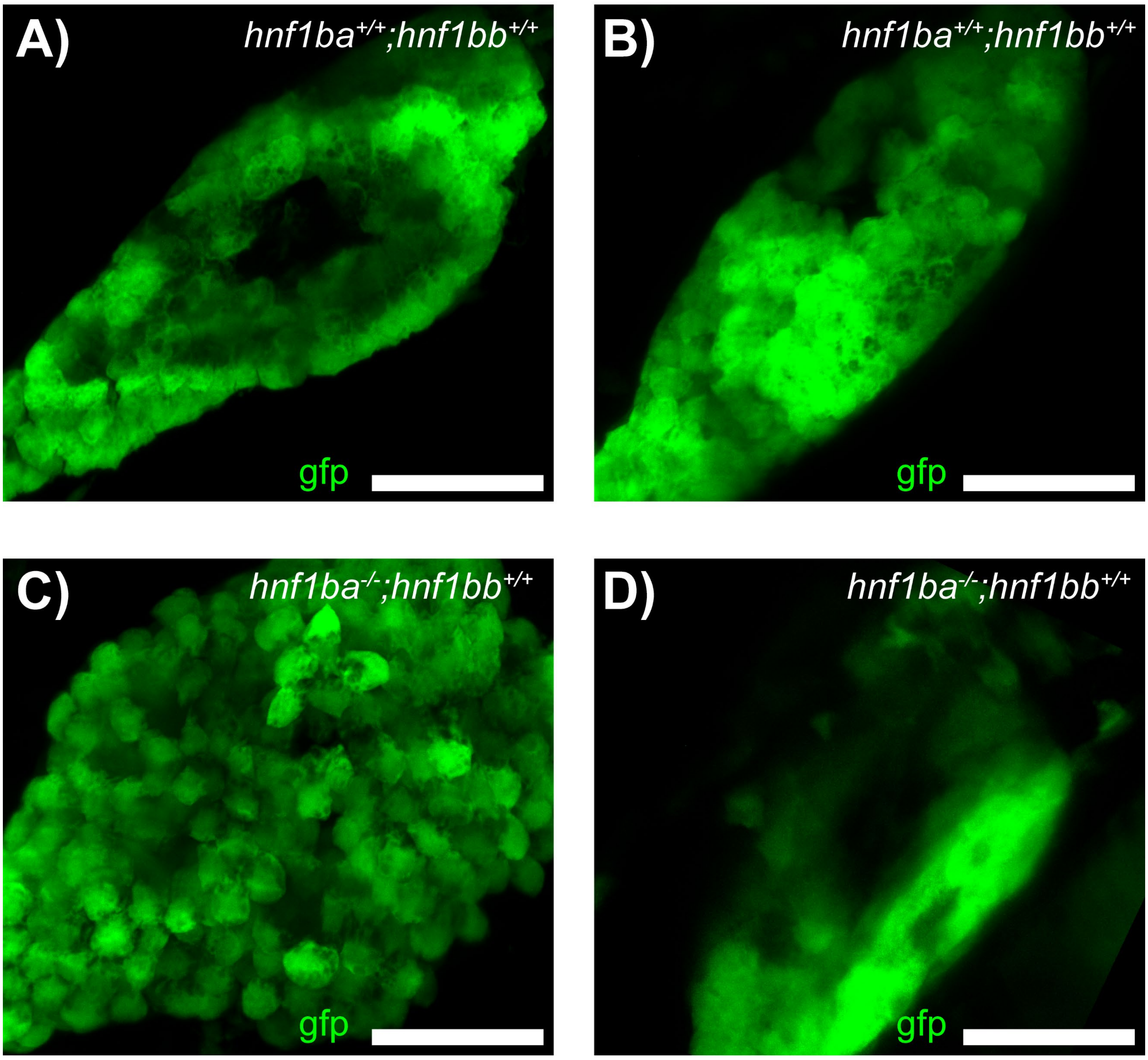


**Supplementary Figure S1. The Tg(wt1b:EGFP) line was used to enable the observation of the exocrine pancreas in 96 hpf larvae.** This transgenic model is characterised by GFP expression in the kidneys and exocrine pancreas, regulated by the Wilms tumour 1b promoter. The panels illustrate the exocrine pancreas in individuals with $hnf1ba^{+/+};hnf1bb^{+/+}$(wild-type) **(A-B)** and $hnf1ba^{-/-};hnf1bb^{+/+}$ **(C-D)** genotypes. Few mutants displayed a disorganised distribution of exocrine cells (n=5); scalebar, 30 µm.

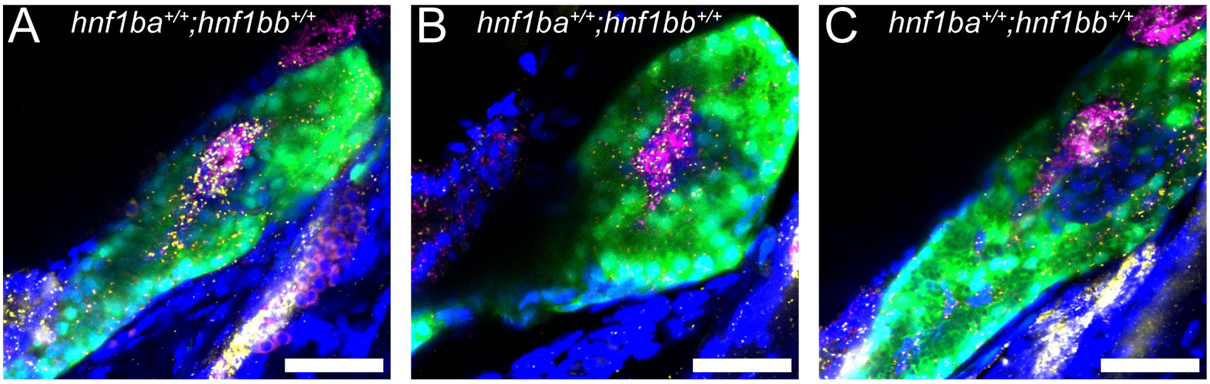



**Supplementary Figure S2. In situ hybridisation of *hnf1b* paralogs in 96 hpf wild-type larvae. (A-C)** Representative images showing the expression of *hnf1ba* and *hnf1bb* in the pancreas of 96 hpf wild-type larvae (n=10). *hnf1ba* signal is shown in magenta, *hnf1bb* signal in yellow, GFP in green, and DAPI in blue. Scale bar = 30 µm.

**A)**

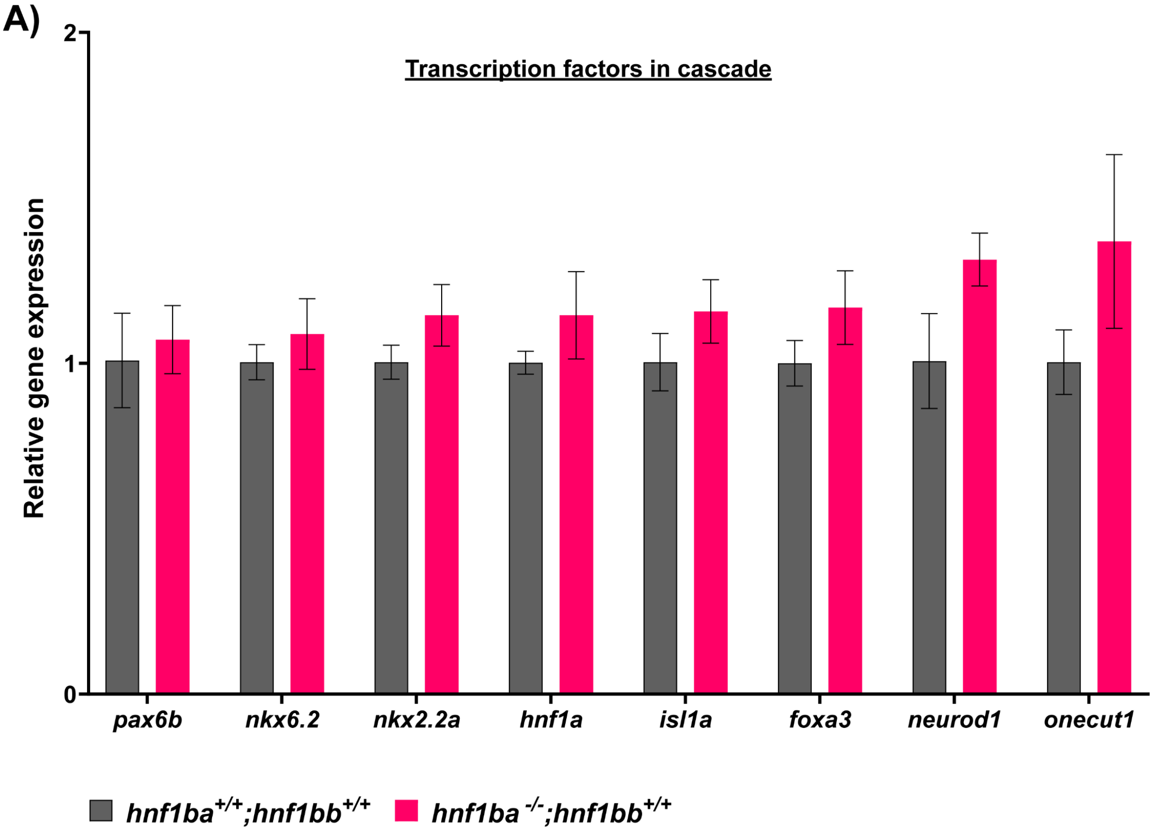

Transcription factors in cascade
Relative gene expression
2
1
0
pax6b
nkx6.2
nkx2.2a
hnf1a
isl1a
foxa3
neurod1
onecut1
$hnf1ba^{+/+};hnf1bb^{+/+}$
$hnf1ba^{-/-};hnf1bb^{+/+}$


**B)**

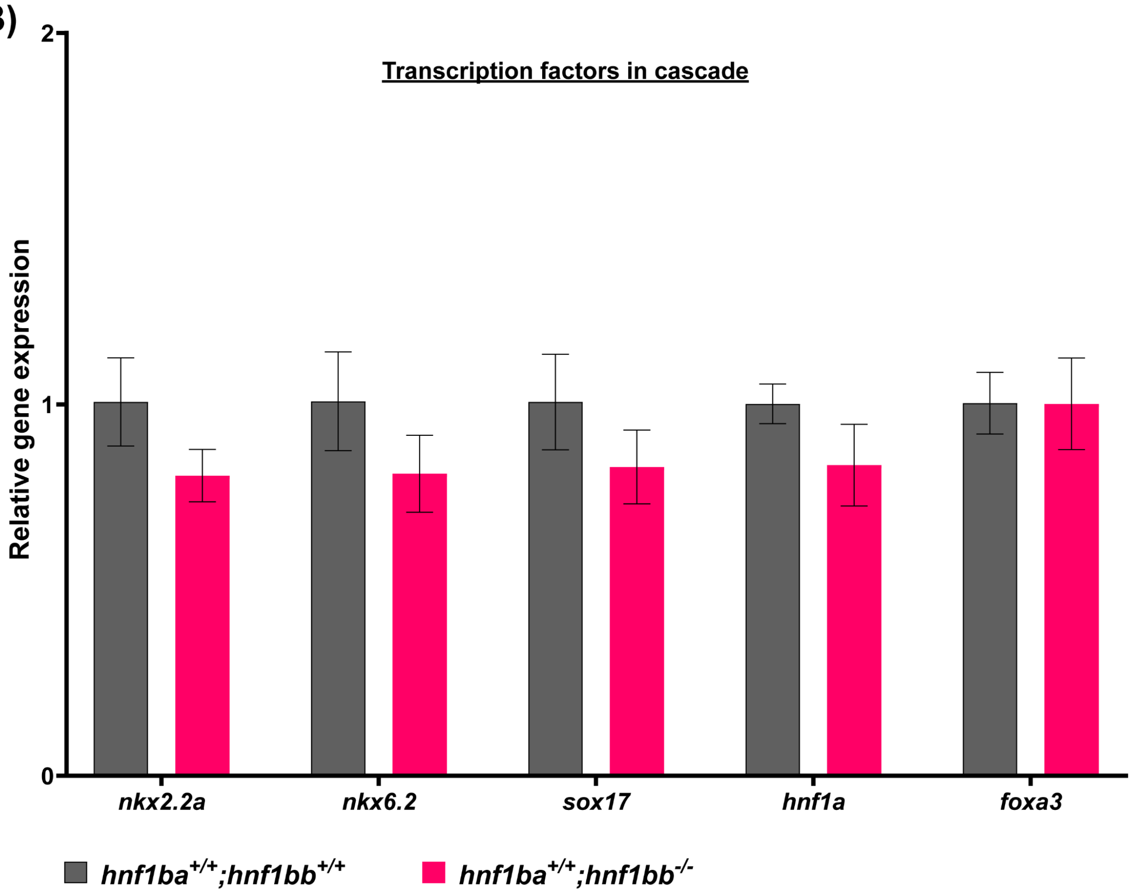

Transcription factors in cascade
Relative gene expression
2
1
0
nkx2.2a
nkx6.2
sox17
hnf1a
foxa3
$hnf1ba^{+/+};hnf1bb^{+/+}$
$hnf1ba^{+/+};hnf1bb^{-/-}$


68

**Supplementary Figure S3. Transcription factors involved in pancreatic development that show no significant expression changes following loss of *hnf1b* paralogs.** Relative mRNA expression levels of pancreatic transcription factors were assessed by qPCR in (A) 96 hpf $hnf1ba^{+/+};hnf1bb^{+/+}$ and $hnf1ba^{-/-};hnf1bb^{+/+}$ zebrafish larvae and (B) 120 hpf $hnf1ba^{+/+};hnf1bb^{+/+}$ and $hnf1ba^{+/+};hnf1bb^{-/-}$ larvae. ΔCt values were normalised to the housekeeping genes *tmem50a* and *uba52*. Data are presented as mean ± SD from six independent biological replicates per genotype. Statistical significance was assessed using multiple unpaired two-tailed t-tests with Welch’s correction, followed by false discovery rate (FDR) correction using the two-stage step-up method of Benjamini, Krieger, and Yekutieli ($Q < 0.1$) (Benjamini et al., 2006).
